# Glycosylation-dependent regulation of ectonucleoside triphosphate diphosphohydrolase 5 activity

**DOI:** 10.64898/2026.12.28.777134

**Authors:** Kazumasa Sakurai, Takuma Shiraki

**Affiliations:** High Pressure Protein Research Center, Institute of Advanced Technology, Kindai University, 930 Nishimitani, Kinokawa, Wakayama 649-6493, Japan; Department of Science and Technology on Food Safety, Faculty of Biology-Oriented Science and Technology, Kindai University, Wakayama 649-6493, Japan

**Author notes:** Corresponding author: Kazumasa Sakurai; (ex. 5004).

**Keywords:** ENTPD5, *Pichia pastoris*, glycosylation, solubility, enzymatic activity, allostery

## Abstract

Ectonucleoside triphosphate diphosphohydrolase 5 (ENTPD5) is an endoplasmic reticulum (ER) UDPase implicated in glycoprotein quality control and cancer progression. However, the effects of its N-glycosylation on its biochemical properties remain unclear. Here, recombinant ENTPD5 was expressed in the methylotrophic yeast *Pichia pastoris* and purified as high-mannose and hyper-mannose forms. Mutational analysis identified Asn232, but not Asn368, as the major N-glycosylation site under the expression conditions used. Sequence alignment further showed that the corresponding N-glycosylation sequon is conserved among the vertebrate ENTPD5 orthologs examined. Circular dichroism measurements revealed similar apparent thermal transition temperatures among the deglycosylated, high-mannose, and hyper-mannose forms. However, the glycosylated forms remained soluble even after heat denaturation, whereas the signal from the deglycosylated form was markedly reduced. UDPase activity was quantified by 1D ^1^H nuclear magnetic resonance (NMR) spectroscopy and analyzed using a standard Michaelis–Menten model. The high-mannose form showed a lower catalytic efficiency (*k*_cat_/*K*_m_ = 9.32 × 10^4^ M^−1^ s^−1^) than the deglycosylated form (3.33 × 10^5^ M^−1^ s^−1^). This difference mainly reflected the higher *K*_m_ of the high-mannose form. These findings suggest that glycosylation state is associated with differences in ENTPD5 activity and thermal unfolding behavior, raising the possibility of allosteric regulation. We discuss how these molecular properties relate to the biological function of ENTPD5 in the ER and to drug design targeting ENTPD5.

**Graphical Abstract:** 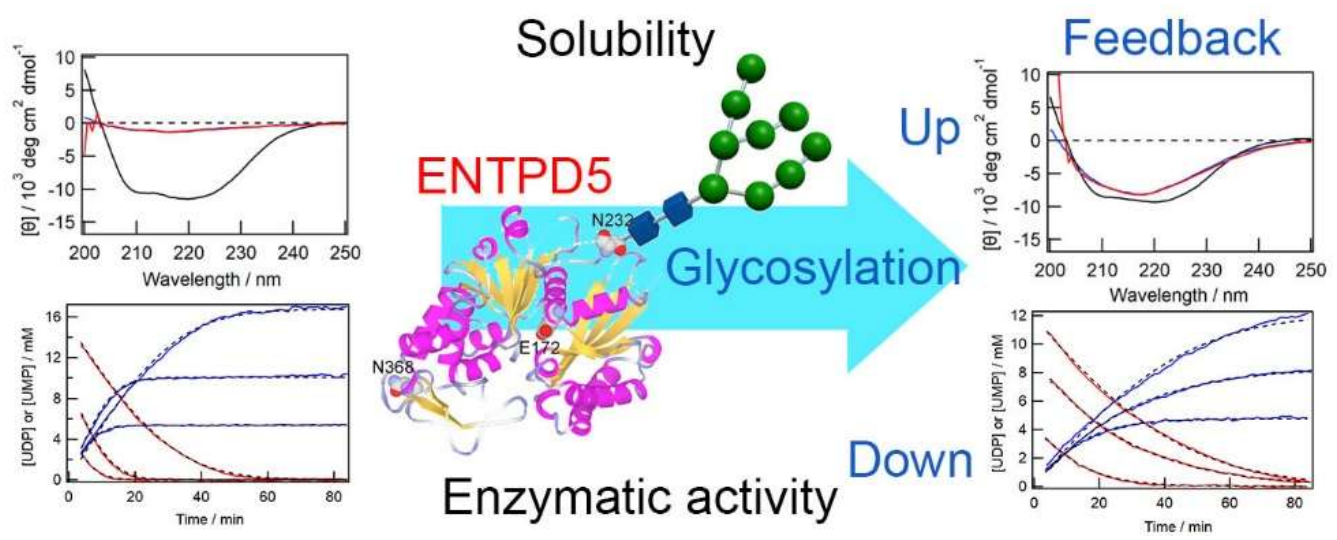

---

In cancer cells, the expression of growth factors and their receptors is greatly enhanced. In the endoplasmic reticulum (ER), these proteins are properly folded with the help of chaperones and transported by the trafficking machinery. Because the high demand for protein synthesis in cancer cells tends to exceed the capacity of the ER, protein folding and trafficking are often disrupted. This condition is called ER stress. Ectonucleoside triphosphate diphosphohydrolase 5 (ENTPD5) is thought to alleviate ER stress in cancer cells.^1,2^

ENTPD5 is an ER-resident enzyme. In the ER, the glucose moiety of imported UDP-glucose is used in the UGGT/calnexin/calreticulin glycoprotein-folding system. The remaining UDP is hydrolyzed by ENTPD5 into UMP.^3^ The resulting UMP serves as a counter-substrate for the ER UDP-glucose antiporter, which in turn imports UDP-glucose into the ER.^4^ Many cell-surface receptors associated with the PI3K/Akt pathway are glycoproteins; therefore, ENTPD5 likely contributes to enhancing this signaling pathway through the UGGT/calnexin/calreticulin glycoprotein folding system.^2,3,5^ Of note, ENTPD5 has been reported to be overexpressed in several cancers.^2,6^ ENTPD5 knockdown has been reported to suppress tumor growth or metastatic colonization in experimental cancer models.^2,6^ However, *Entpd5*-deficient mice develop progressive liver disease and spermatogenic defects^7^, indicating that ENTPD5 also has important functions in normal tissues. These reports suggest that ENTPD5 is a promising target for cancer therapy, although potential effects on normal tissues should be considered. Nevertheless, only a limited number of reports on small-molecule inhibitors have been published to date.^1^

ENTPD5 itself is a glycoprotein.^8,9^ Its molecular weight is 47.5 kDa. Considering that ENTPD5 is associated with the UGGT/calnexin/calreticulin glycoprotein-folding system, we hypothesized that its enzymatic activity, solubility, and functional availability in the ER may depend on its glycosylation state. If the glycosylation status of ENTPD5 reflects ER glycosylation capacity, changes in its activity and solubility could provide a feedback-like link between this capacity and ENTPD5 function. To examine the biochemical basis of this possibility, we prepared recombinant ENTPD5 and examined the glycosylation dependence of its physicochemical properties and UDPase activity. We also assessed the evolutionary conservation of its putative N-glycosylation sites.

To obtain ENTPD5 samples for *in vitro* experiments, we used the methylotrophic yeast *Pichia pastoris* as the expression host because this system takes advantage of the ER–Golgi secretion pathway and has a distinct glycosylation system.^10,11^ Indeed, we successfully obtained glycosylated ENTPD5 using the *P. pastoris* system. The expressed ENTPD5, however, was present in multiple glycosylation states: the high-mannose form and the hyper-mannose form. Mutational analysis confirmed Asn232 as a glycosylation site. Sequence analysis further revealed broad conservation of the corresponding N-glycosylation sequon among vertebrate ENTPD5 orthologs. Glycosylation was found to enhance the solubility of ENTPD5. It also affected the UDPase activity of ENTPD5, raising the possibility that glycosylation modulates both catalytic activity and the availability of soluble ENTPD5, thereby contributing to the homeostasis of ER glycoprotein quality control. Understanding this regulation may also inform future efforts to modulate ENTPD5 activity for cancer therapy.

## Materials and Methods

### Construction of expression vector

The wild-type ENTPD5 gene, corresponding to UniProtKB accession O75356, was synthesized by Eurofins Genomics (Tokyo, Japan). We used an ENTPD5 gene encoding a protein lacking the N-terminal 43 residues (ΔN43), because residues 1-24 are predicted to form an ER signal peptide (Fig. SI1) and AlphaFold predicts that a well-defined secondary structure begins at Ser44. A DNA fragment encoding ΔN43-ENTPD5 was amplified by PCR from the synthesized ENTPD5 gene using the XhoIEAHisNt and CtEcoRI primers (Table 1). The PCR product was treated with *Xho*I and *Eco*RI, and the obtained DNA fragment was cloned between the corresponding restriction sites of pPIC11^12^, generating pPIC11/ΔN43-ENTPD5. To introduce the mutations at the putative N-glycosylation sites (N232Q or N368Q) in the ENTPD5 gene sequence, the QuikChange method was applied using the forward and reverse primers (232QST_F, 232QST_R, 368QFT_F, and 368QFT_R) (Table 1).

**Table 1.**
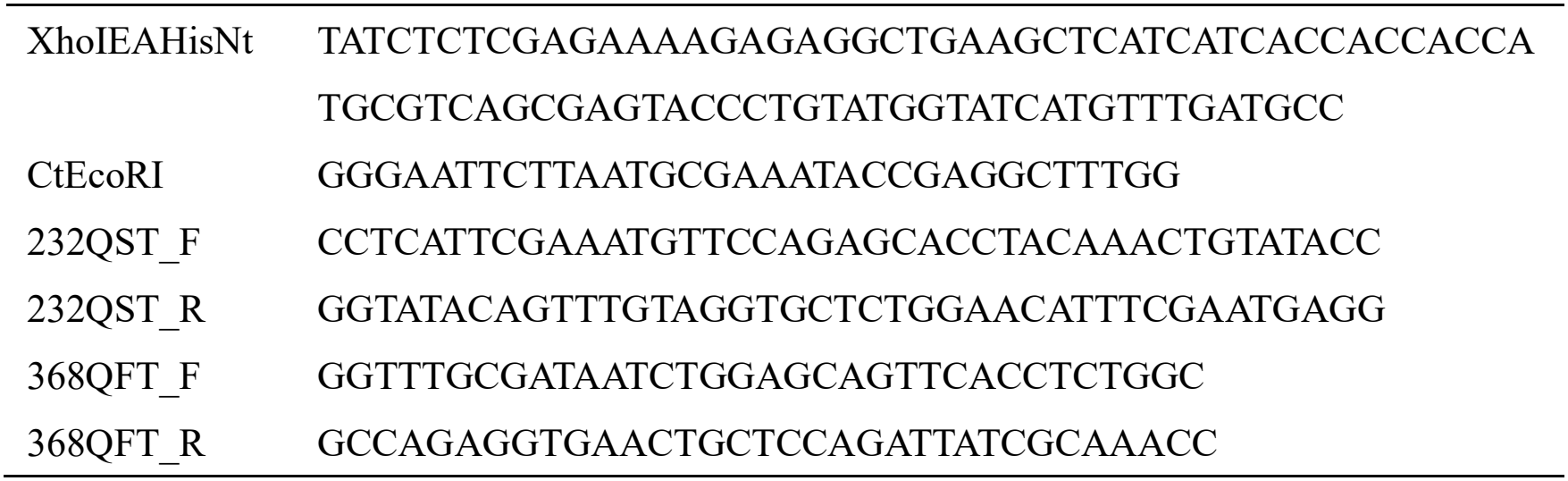
The sequences of the primers used.

### Transformation of *P. pastoris*

The plasmid pPIC11/ΔN43-ENTPD5 was digested with *Stu*I, and the linearized vector was introduced into the *P. pastoris* strain GS115 (*his4*). Electroporation was performed in 0.2-cm cuvettes at 1.7 kV, 25 μF, and 400 Ω, using a Gene Pulser (Bio-Rad, Richmond, CA). Immediately after pulsing, 1 mL of 1 M sorbitol was added to the cuvette. Cells were plated onto RDB agar for the selection of *HIS4* transformants. The obtained transformants were incubated in 3mL of BMGY for 2 days at 30°C with shaking. The cells were then collected by centrifugation, resuspended, and incubated in 1 mL of BMMY for one additional day. The secretion of ENTPD5 into the medium was checked using SDS-PAGE. The transformant with the highest ENTPD5 expression level was selected for the subsequent large-scale cultures.

### Mass Culture of *P. pastoris*

The *P. pastoris* transformants were precultured in 15 mL of BMGY or YPD. The preculture was transferred into 1 L of BMGY or BMG medium. Mass culture was performed at 30°C in a 1-L jar fermenter (Mitsuwa Frontech Corp., Osaka, Japan) as described previously ^12^. The pH of the medium was maintained at 5.8 by adding a 5.0 N KOH solution. The culture was maintained until the wet cell weight reached 90–150 g/L. To induce AOX1 transcription, we either added methanol to the culture or replaced the medium with BMMY or BMM by centrifuging the cells and subsequently resuspending them. Samples were taken from the jar fermenter at different times, and the protein expression level was monitored by SDS-PAGE. The mass culture was continued until a significant level of expression was confirmed.

### Purification of ENTPD5

The culture medium was centrifuged, and the pH of the obtained supernatant was adjusted to 8.0 with NaOH. Then, it was centrifuged for 15 minutes at 15,000 rpm and passed through a 0.45 μm filter to remove small aggregates. The supernatant was loaded onto a HisTrap column (Cytiva) pre-equilibrated with the adsorption buffer (20 mM Tris-HCl, 400 mM NaCl, 30 mM imidazole, pH 8.0). After loading, the column was washed with the adsorption buffer, and the bound ENTPD5 was eluted with the elution buffer, which contained 500 mM imidazole. The buffer of the elution fraction was replaced with the reaction buffer (25 mM NaPi pH 6.5, 250 mM NaCl, 5 mM MgCl_2_) using a PD-10 desalting column (Cytiva).

The protein fractions were further subjected to size-exclusion chromatography using a HiLoad 16/60 Superdex75 prep grade column (Cytiva). Three main peaks were observed. The first, second, and third peaks were assigned to nonspecific aggregates, the hyper-mannose form, and the high-mannose (Man_8_GlcNAc_2_) form, respectively. The latter two fractions were used for the subsequent experiments.

### PAS staining for detection of glycosylated protein

Based on previous procedures ^13,14^, we performed PAS staining as follows. The gel after SDS-PAGE was shaken in 20% dichloroacetic acid for 30 minutes. After a rinse with distilled water, the gel was shaken in 1% periodic acid and 5% acetic acid for 30 minutes. After a rinse with distilled water, it was further shaken in distilled water for 10 minutes. This step was repeated three times. The gel was shaken in Schiff reagent for 30 minutes in the dark. The gel was then shaken in a solution of 5% sodium sulfite and 5% acetic acid for 10 minutes. Finally, the gel was destained with distilled water.

### Glycan removal from expressed ENTPD5

Hyper-mannose glycans of the obtained ENTPD5 were removed by incubation with 5 mU of endoglycosidase H (Endo H, New England Biolabs) according to the manufacturer’s instructions. Reaction solutions were incubated at 37°C for more than 1 h. Deglycosylated ENTPD5 was further purified by size-exclusion chromatography.

### Multiple sequence alignment and conservation analysis of N-glycosylation sequons

To examine the evolutionary conservation of the predicted N-glycosylation sites of ENTPD5, amino acid sequences of representative vertebrate ENTPD5 proteins were retrieved from UniProt.^15^ Proteins annotated as ENTPD5 in UniProt were selected from human, chimpanzee, macaque, cow, pig, elephant, naked mole-rat, rat, mouse, rabbit, chicken, turtle, frog, and zebrafish. FASTA files of the selected sequences were uploaded to MAFFT version 7.511 ^16,17^, and multiple sequence alignment was performed using the default settings. The UniProtKB accession numbers of the sequences used in the alignment are listed in the Accession Codes section. The alignment was then inspected manually around the regions corresponding to human ENTPD5 N232 and N368. Conservation of N-glycosylation sequons was evaluated based on the consensus sequence N-X-S/T, where X is any amino acid except proline.

### Thermal unfolding monitored by circular dichroism

The far-UV CD spectra were measured using a JASCO Model J-720 spectropolarimeter at 25°C. The data were expressed as mean residue ellipticity, [*θ*]. The protein concentration was 0.15 mg/mL. A quartz cell with a 1-mm path length was used. Thermal unfolding was monitored by ellipticity at 222 nm. The heating and cooling rates were 2°C per minute. The extinction coefficients of the mutants were calculated from their amino acid sequences by the method of Gill and von Hippel ^18^.

### UDPase activity monitored by 1D proton nuclear magnetic resonance (NMR) spectroscopy

The UDPase activity of purified ENTPD5 was assessed by real-time monitoring of the UDPase reaction. We prepared the following reaction solution: 5-20 mM UDP and 5-10 nM ENTPD5 in 25 mM Tris (pH 6.5), 100 mM NaCl, and 5 mM MgCl_2_. Immediately after preparation of the solution, time-dependent changes in the amounts of UDP and UMP were monitored by repetitive 1D ^1^H NMR measurements at 25°C. The time-dependent UDP and UMP concentration data were analyzed using standard Michaelis–Menten kinetics. The analysis assumed that the reaction proceeds according to Scheme 1.

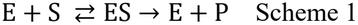

After NMR measurements, time-dependent substrate concentrations, [S], were obtained from the spectra and analyzed using a conventional Michaelis–Menten model to determine *K*_m_ and *k*_cat_. The relationship between substrate concentration ([S]) and reaction rate (*v*) is given by:

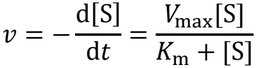

Integration of this equation gives:

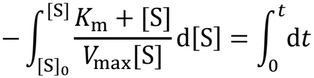

where *V*_max_ = [E]_0_ *k*_cat_. The integrated Michaelis–Menten equation can be solved analytically using the Lambert W function, which is the inverse function of *f*(*x*) = *x*e*^x^*, as follows:

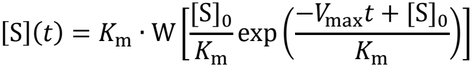

This expression allows [S] to be written explicitly as a function of *t*.^19^ Assuming that the initial product concentration is zero, the product concentration, [P], was also calculated from [S] as follows:

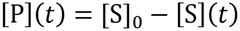

The kinetic parameters were determined by fitting the substrate and product concentration time courses calculated from the analytical solution to the experimental data. The *K*_m_ and *k*_cat_ values were determined by fitting the theoretical curves to the data using Igor Pro (WaveMetrics, OR). For each species, several data sets obtained under different enzyme and substrate concentrations were fitted individually to determine the *K*_m_ and *k*_cat_ values.

## Results

### Glycosylation pattern of ENTPD5 expressed in *P. pastoris*

As mentioned in the Introduction, we hypothesized that the physicochemical properties of ENTPD5 are glycosylation-dependent. To obtain a glycosylated ENTPD5 sample, we used the *P. pastoris* expression system. Although we successfully obtained a protein sample through this system, the glycosylation state of ENTPD5 was heterogeneous. The His-tag-purified sample from the culture supernatant showed mainly two bands, with apparent molecular weights of 80 kDa and 45 kDa (Fig. 1A). In the *P. pastoris* expression system, a Man_8_GlcNAc_2_ (high-mannose) glycan is added to the translated proteins in the ER and additional mannose residues are subsequently added (hyper-mannose) in the Golgi apparatus.^20^ The prominent PAS staining of the 80 kDa band indicated that this fraction was the hyper-mannose form (Fig. 1B). The protein sample was subjected to size-exclusion chromatography. Three main peaks were observed (Fig. 1C). The second peak (at a retention time of 82 min) and third peak (at 87 min) were considered to correspond to the hyper-mannose form and the high-mannose (Man_8_GlcNAc_2_) form, respectively.^20^ Whereas oligomerization, including dimer formation, has been reported for the membrane-bound NTPDases 1–3 ^21–23^, our results suggest that the high-mannose form of ENTPD5 was predominantly monomeric under the experimental conditions used in this study. On the other hand, the first peak at 65 minutes is likely a nonspecific aggregate.

**Figure 1.**
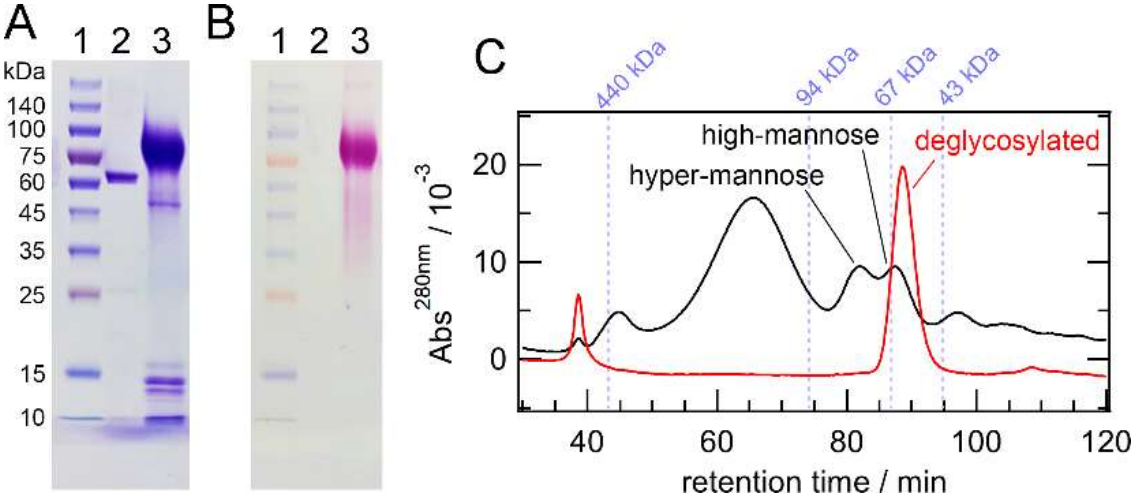
CBB (A) and PAS (B) staining of the ENTPD5 sample expressed in *P. pastoris*. In both gels, lane 1: protein markers, lane 2: 0.3 mg/mL BSA (67 kDa) as reference, lane 3: Ni-column-purified ENTPD5 sample. (C) Gel-filtration chromatograms after Ni-column purification (black) and after glycan cleavage by Endo H (red). The elution peaks of the Ni-column-purified sample at retention times of 82 and 87 minutes (black) correspond to the hyper-mannose and high-mannose forms, respectively. The peak at 88 minutes (red) of the Endo H-treated ENTPD5 corresponds to the deglycosylated form.

### Identification of the glycosylation site

The ΔN43-ENTPD5 construct used in this study has two putative glycosylation sequons, N^232^ST and N^368^FT. We prepared two mutants, Q^232^ST and Q^368^FT, to identify which asparagine residue is glycosylated. The electrophoresis results showed that the Q^232^ST band at around 42 kDa had a slightly lower apparent molecular weight than that of WT, whereas that of Q^368^FT was similar to that of WT (Fig. SI2), indicating that the N232Q mutation resulted in the loss of the high-mannose glycan. From this result, we concluded that Asn232 is the glycosylation site, consistent with a previous report.^8^ According to the AlphaFold structure, both Asn232 and Asn368 are located on loops and exposed to the solvent (Fig. 2A). Thus, the reason why only Asn232 is glycosylated is unclear.

**Figure 2.**
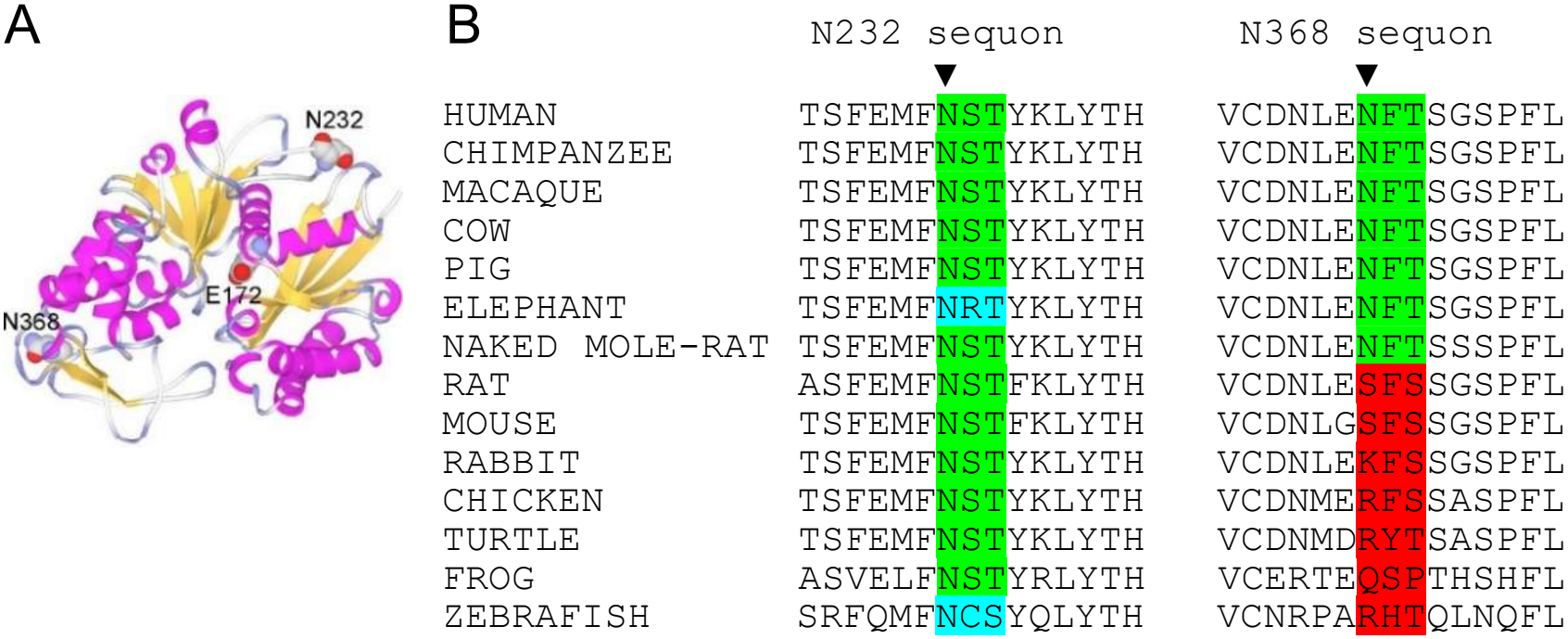
Analysis of ENTPD5 glycosylation sites. (A) AlphaFold structure of ENTPD5 shown as a ribbon model. The catalytic residue, Glu172, and the putative glycosylation sites, Asn232 and Asn368, are shown as ball models. (B) Alignment of regions containing the N232 and N368 N-glycosylation sequons of ENTPD5. Representative ENTPD5 amino acid sequences annotated in UniProt^15^ were aligned using MAFFT version 7.511^16,17^. Regions corresponding to human ENTPD5 N232 and N368 are shown. The asparagine residues corresponding to human N232 and N368 are indicated by arrowheads. The relevant sequences are highlighted. Green indicates sequons identical to the human sequence, and cyan indicates N-X-S/T sequons with substitutions within the sequon. Red indicates sequences that do not conform to the N-X-S/T consensus motif.

Next, we prepared a deglycosylated form. Based on the preliminary assessment of the deglycosylation efficiencies of several glycosidases (Fig. SI3), we selected Endo H for subsequent glycan removal. The red curve in Fig. 1C shows the gel-filtration pattern of the Endo H-treated ENTPD5 sample. One major peak at a later retention time than that of the high-mannose form was observed, indicating that all glycan residues except for the first GlcNAc had been successfully removed.

### Broad conservation of the N-glycosylation sequon at N232 among vertebrate ENTPD5 orthologs

To determine whether the N232 residue is evolutionarily conserved, we aligned representative ENTPD5 amino acid sequences annotated in UniProt using MAFFT (Fig. 2B and Fig. SI4). The alignment showed that the experimentally identified N232 site is much more strongly conserved than the predicted N368 site. The N232-equivalent site was conserved as an N-X-S/T sequon in all examined vertebrate ENTPD5 sequences. In most examined mammalian, avian, reptilian, and amphibian sequences, this site was conserved as NST. Elephant was the only mammalian species examined in which this sequon was NRT. Zebrafish also retained the corresponding site as NCS; both NRT and NCS conform to the N-X-S/T consensus motif for N-glycosylation. Thus, the N232-equivalent site was preserved as an N-glycosylation sequon across all examined vertebrate ENTPD5 sequences. In contrast, the N368 NFT sequon showed lower conservation. The NFT sequon was retained in human, chimpanzee, macaque, cow, pig, elephant, and naked mole-rat ENTPD5, whereas the corresponding asparagine was absent in rat, mouse, rabbit, chicken, turtle, frog, and zebrafish. Thus, among the two predicted N-glycosylation sites, N232 showed substantially stronger conservation as an N-glycosylation sequon. This conservation pattern is consistent with the above biochemical identification of N232 as the major N-glycosylation site of ENTPD5.

### Characterization of thermal stability of the differently glycosylated ENTPD5 species

Glycosylation often alters the stability of proteins.^24^ Because ENTPD5 functions in the ER lumen, its ability to maintain a properly folded and soluble state may be important for its functional availability. We therefore examined whether N-glycosylation affects the secondary structure, thermal stability, and unfolding behavior of ENTPD5 using circular dichroism (CD) spectroscopy.

First, we checked whether these species adopt well-defined secondary structures. Figure 3A shows the CD spectrum of deglycosylated ENTPD5. The α-helical and β-sheet contents predicted by BeStSel ^25^ from the far-UV CD spectrum of deglycosylated ENTPD5 were 29.2% and 19.3%, respectively, indicating that the *Pichia*-expressed ENTPD5 has a well-defined structure. Furthermore, the secondary-structure contents were consistent with those of the AlphaFold structure, in which the α-helix and β-sheet contents were predicted to be 32.4% and 23.4%, respectively (Fig. 2A).

**Figure 3.**
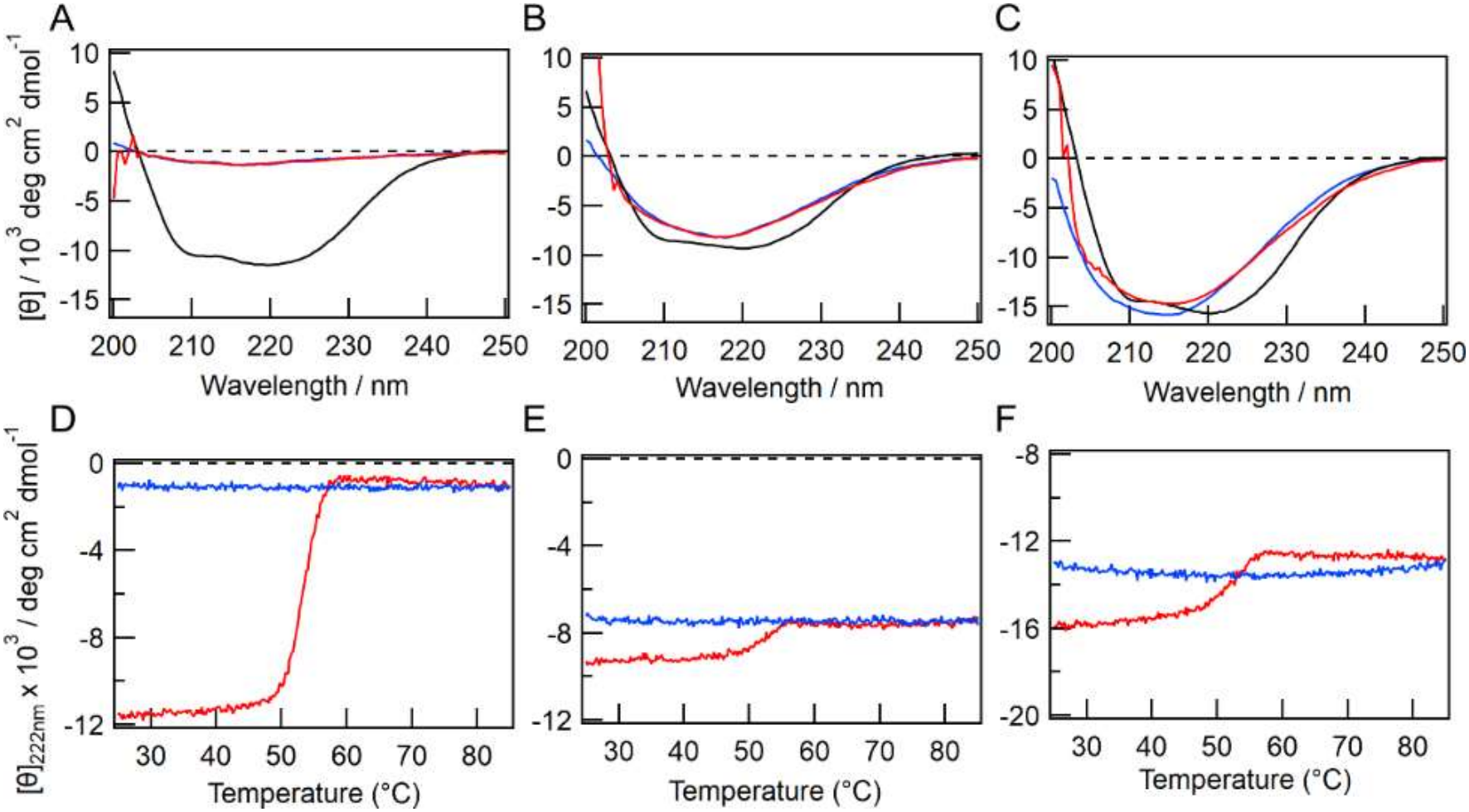
Thermal denaturation and renaturation experiments monitored by CD. (A-C) CD spectra of deglycosylated ENTPD5 (A), high-mannose ENTPD5 (B), and hyper-mannose ENTPD5 (C). The spectra obtained at 25°C and 85°C are shown in black and red, respectively. The spectra obtained after cooling down to 25°C were shown in blue. (D-F) The temperature-dependent ellipticities for deglycosylated ENTPD5 (D), high-mannose ENTPD5 (E), and hyper-mannose ENTPD5 (F). The melting and cooling curves of the ENTPD5 species are shown in red and blue, respectively.

The high-mannose form (Fig. 3B) and hyper-mannose form (Fig. 3C) showed weaker and stronger CD signals, respectively, than the deglycosylated form. Although the glycan portion also contributes to the CD signal, BeStSel cannot account for this effect when analyzing CD spectra. The degree of this contribution varies among glycoproteins; Chu et al.^26^ showed almost no contribution from the glycan to the spectral shape, whereas other groups showed that the glycan portion enhanced the spectral intensity^27,28^. In the latter case, the effect of the glycan on the spectral shape depends on the mass of the glycan portion, making it difficult to predict the spectral shape for individual glycoproteins. In the case of ENTPD5, the high-mannose glycan did not alter the spectral shape substantially, whereas the hyper-mannose glycan increased the magnitude of the negative ellipticity by approximately 1.4-fold ([*θ*] at 222 nm for the deglycosylated form was -11000, whereas that for the hyper-mannose form was -15000). Based on the [*θ*] value of the deglycosylated form, the contributions from the polypeptide part and glycan part are estimated to be two thirds and one third of the total intensity, respectively. However, the overall similarities in their spectral shapes indicate that these species also adopt well-defined secondary structures.

We then investigated the thermal denaturation and its reversibility in these species (Fig. 3D-F). The CD spectrum of deglycosylated ENTPD5 disappeared at 85°C, indicating that deglycosylated ENTPD5 denatured and aggregated at 85°C. The melting curve indicated that denaturation occurred at around 53°C. Cooling did not induce any recovery of the CD signal, indicating that denaturation and aggregation were irreversible. The high-mannose and hyper-mannose forms of ENTPD5 showed slightly different behaviors: They showed similar *T*_m_ values to that of deglycosylated ENTPD5. Their cooling curves from 85°C to 25°C also did not show any recovery of the CD signal, indicating that the denaturation was also irreversible. However, their spectra were still observable even at 85°C, and the spectral shapes indicated that these ENTPD5 species were not completely unfolded but rather retained significant amounts of secondary structure. One might be concerned that the residual spectra were attributable to the glycan portions. However, the contribution of the polypeptide portion to [*θ*] is estimated to be -11000 deg cm^2^ dmol^−1^ based on the results of the heat-cool treatment of the deglycosylated form (Fig. 3A). A similar degree of contribution is expected from the polypeptide portions of the high-mannose and hyper-mannose forms. For example, the high-mannose form showed a [*θ*]_222nm_ value of -8000 after cooling down, which is of almost the same order of magnitude as the estimated contribution from the polypeptide portion in the deglycosylated form (Fig. 3A), indicating that not only the glycan portion but also the polypeptide portion remained soluble and observable. Thus, we concluded that both glycosylated forms remain soluble even after heat denaturation. Furthermore, the remaining spectral shapes indicate that the remaining ENTPD5 retains a certain amount of secondary structure. These observations indicate that the glycan contributes to the retention of secondary structures and the enhancement of protein solubility and may contribute to subsequent retention in the ER.

These results suggest that N-glycosylation does not substantially increase the apparent thermal stability of ENTPD5 but rather helps preserve a soluble protein population with native-like structural features. Such an anti-aggregation effect may be particularly relevant in the ER lumen, where ENTPD5 functions in a crowded environment that imposes a high burden on protein folding and quality control. Therefore, the conserved N232 glycan may help maintain ENTPD5 in a soluble and functionally available state, thereby supporting the ER environment required for glycoprotein maturation.

### NMR measurement for quantification of enzymatic activity of ENTPD5

Attached glycans could alter the fluctuations of protein molecules and subsequently affect enzymatic activities. ^29–31^ To quantify UDPase activity, we monitored ENTPD5 UDPase reactions using proton NMR spectroscopy. Fig. 4A shows the 1D ^1^H NMR spectra of UDP (the substrate of the reaction, red) and UMP (the product of the reaction, blue). Fig. 4B shows the time-dependent spectral changes during UDP hydrolysis in the presence of ENTPD5. The peak at 4.15 ppm, derived from UDP, decreased (red arrow) whereas the peak at 4.00 ppm, derived from UMP, increased (blue arrow) with time. Figs. 4C-E show the time courses of the UDP and UMP concentrations. In this study, we aimed to compare the apparent enzymatic activities of ENTPD5 species with different glycosylation states, rather than to fully describe the detailed catalytic mechanism of ENTPD5. We therefore analyzed the data using the standard and widely accepted Michaelis–Menten model. Measurements were repeated three times or more with different enzyme/substrate concentrations, and the obtained data were fitted individually to determine the *k*_cat_ and *K*_m_ values (Figs. 4C-E, broken lines; see Materials and Methods).

**Figure 4.**
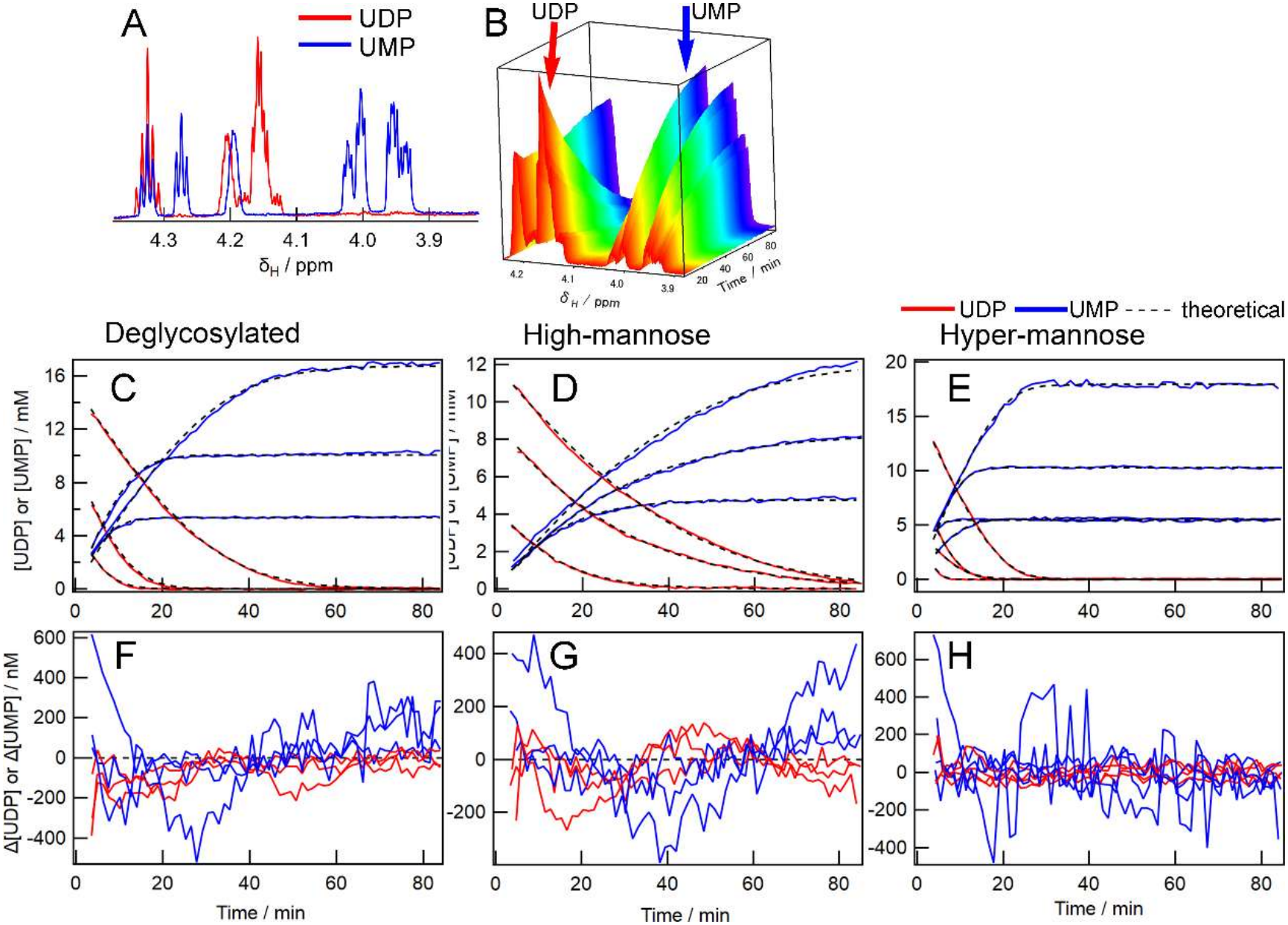
Analysis of the enzymatic parameters, *K*_m_ and *k*_cat_, of ENTPD5 in different glycosylation states using NMR. (A) 1D ^1^H NMR spectra of 10 mM UDP (red) and 10 mM UMP (blue). (B) Time-dependent spectral changes upon addition of ENTPD5 to the 10 mM UDP solution. A slice of the 3D plot corresponds to a single 1D ^1^H spectrum. (C-E) Fitting of the time-dependent concentrations of UDP (red) and UMP (blue) in the presence of deglycosylated ENTPD5 (C), high-mannose ENTPD5 (D), and hyper-mannose ENTPD5 (E), measured at various protein concentrations and initial UDP concentrations. The red and blue solid lines represent the observed UDP and UMP concentrations, respectively. The black dashed lines represent the fitted theoretical curves. (F-H) The residuals of the fits, *i.e.*, the observed data curves minus the obtained fitted curves, for deglycosylated ENTPD5 (F), high-mannose ENTPD5 (G), and hyper-mannose ENTPD5 (H).

The fitting results are summarized in Table 2. As the hyper-mannose form is likely absent in the human body, we focus our discussion on the results for the deglycosylated and high-mannose forms. As expected, the ENTPD5 activity was found to be dependent on the glycosylation state. The *k*_cat_/*K*_m_ values indicate that the catalytic efficiency of the deglycosylated form is approximately 3.6-fold higher than that of the high-mannose form. The lower catalytic efficiency of high-mannose ENTPD5 is mainly attributable to an increase in the *K*_m_ value upon glycosylation, whereas the *k*_cat_ values were similar. Although the molecular basis of this glycosylation-dependent modulation remains unclear, we discuss possible mechanisms in the following section based on current knowledge.

**Table 2.**
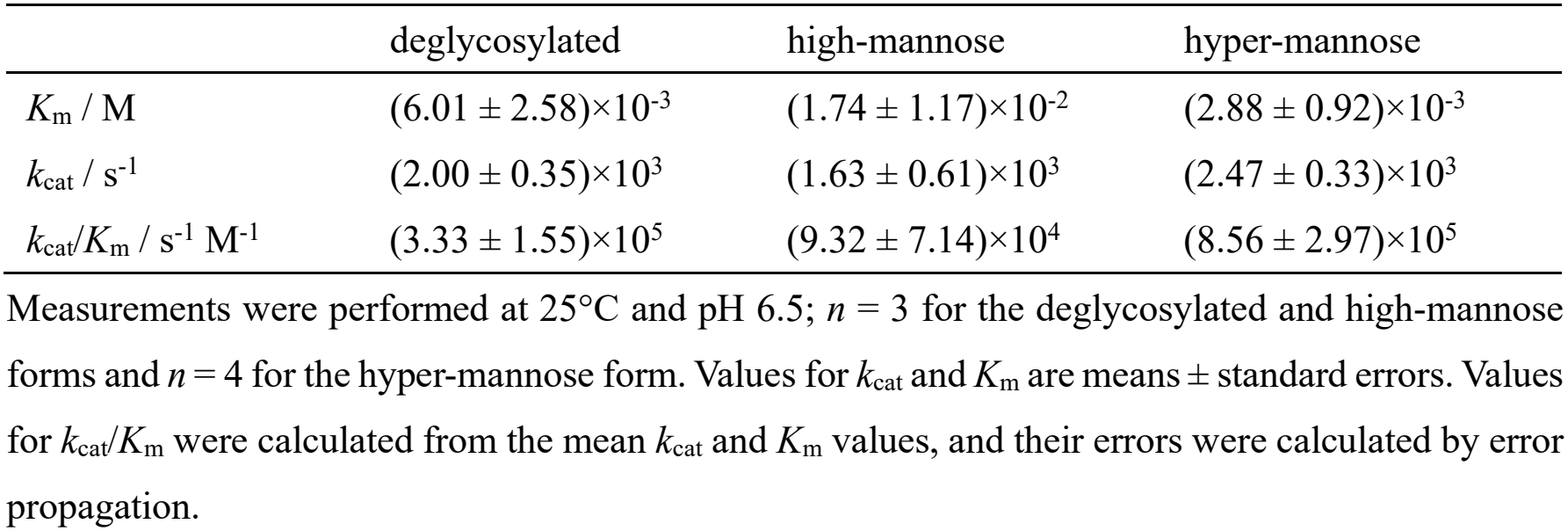
Enzymatic parameters obtained for each ENTPD5 species.

Measurements were performed at 25°C and pH 6.5; *n* = 3 for the deglycosylated and high-mannose forms and *n* = 4 for the hyper-mannose form. Values for *k*_cat_ and *K*_m_ are means ± standard errors. Values for *k*_cat_/*K*_m_ were calculated from the mean *k*_cat_ and *K*_m_ values, and their errors were calculated by error propagation.

In addition, for the deglycosylated and high-mannose forms of ENTPD5, we found systematic deviations between the theoretical curves and the experimental data (Figs. 4 F, G). The obtained time-dependent product concentrations (UMP, blue) were lower than the theoretical curves during the increasing phase. Because the standard Michaelis–Menten model used here assumes that the product does not interfere with the reaction between the enzyme and the remaining substrate, these findings raise the possibility that the product itself lowers the production rate, suggesting a product inhibition mechanism. Indeed, the deviation of the data from the theoretical curve became larger at higher initial substrate concentrations (Figs. 4F, G). Another interesting point is that, in the case of hyper-mannose ENTPD5, such deviations were not prominent, suggesting that product inhibition may be less pronounced in this species.

## Discussion

In this study, we aimed to characterize the physicochemical properties of glycosylated ENTPD5. For this purpose, we examined the *Pichia* expression system. Expression of ENTPD5 in *E. coli* and insect cells had already been reported by Durst et al.^1^ On the other hand, the *P. pastoris* system often provides expression yields comparable to those of *E. coli*, while retaining the ability to perform glycosylation like insect cells. As a result, a sufficient yield of glycosylated ENTPD5 was obtained with the *P. pastoris* system. Importantly, mutational analysis identified N232, but not N368, as the major glycosylation site in ENTPD5 expressed in *P. pastoris*. The attached glycan is considered to be the high-mannose type. As ENTPD5 is an ER-resident protein, this type of glycan is appropriate for studying the effects of glycosylation on the physicochemical properties of ENTPD5.^32^

Using the obtained samples, we found that N232 glycosylation modulates the physicochemical properties of ENTPD5, including its solubility, as well as its UDPase activity. Together with the broad conservation of the N232 glycosylation sequon, these findings suggest that glycosylation may serve as a conserved regulatory element of ENTPD5 function in the ER.

### (1) Stability, reversibility of unfolding, and solubility of glycosylated ENTPD5

Heat-denaturation experiments showed that glycosylation contributes at least to maintaining ENTPD5 solubility after thermal denaturation. Our CD analysis showed that deglycosylated, high-mannose, and hyper-mannose ENTPD5 have similar spectral shapes and comparable apparent thermal transition temperatures. Thus, N-glycosylation does not appear to markedly stabilize the native fold of ENTPD5. In contrast, the glycosylation state strongly affected the behavior after thermal unfolding. Glycosylated ENTPD5 species remained soluble enough to give detectable CD spectra after heating and cooling, whereas deglycosylated ENTPD5 lost the CD signal irreversibly, probably due to aggregation. These observations suggest that the N232 glycan stabilizes the soluble state rather than the native fold of ENTPD5. In the ER lumen, such an anti-aggregation effect may help maintain a soluble and functionally available pool of ENTPD5 under folding stress, thereby supporting the glycoprotein maturation environment.

### (2) Possible allosteric regulation of ENTPD5 UDPase activity by N-glycosylation

We further examined the effect of glycosylation on enzymatic activity. Our NMR-based activity measurements showed that deglycosylated ENTPD5 had a *K*_m_ of 6.01×10^−3^ M and a *k*_cat_ of 2.00×10^3^ s^−1^, whereas high-mannose ENTPD5 had a *K*_m_ of 1.74×10^−2^ M and a *k*_cat_ of 1.63×10^3^ s^−1^. The *K*_m_ value of deglycosylated ENTPD5 was lower than that of high-mannose ENTPD5, whereas *k*_cat_ values were similar. As a result, the *k*_cat_/*K*_m_ value of high-mannose ENTPD5 was approximately 3.6-fold lower than that of the deglycosylated form.

The general physicochemical mechanisms underlying changes in substrate affinity upon protein glycosylation are still controversial. Many reviews indicate that steric hindrance by the glycan can alter enzymatic or biochemical activities by interfering with partner binding.^33,34^ However, because N232 is spatially separated from the catalytic cleft (Fig. 2A), the effect of glycosylation on *K*_m_ is unlikely to arise from direct steric occlusion of UDP binding. Instead, the glycan may alter the conformational ensemble or local dynamics of ENTPD5, thereby changing the population of substrate-binding-competent and highly activated states. Such a mechanism would represent a form of glycosylation-dependent allosteric modulation of activity. There are also several reports of glycosylation-dependent allosteric behavior, in which MD simulations revealed that glycosylation alters the structural dynamics of enzymes, leading to changes in activity.^35,36^ Although the strong conservation of the N232 sequon suggests that glycosylation of this site is physiologically relevant (Fig. 2B and see below), the molecular basis of this potential allosteric effect remains unresolved. To test this possibility, isotopically labeled ENTPD5 could be produced using the *P. pastoris* system ^37–39^ and subsequently analyzed by NMR to investigate its structural dynamics.

### (3) Potential biological significance of ENTPD5 glycosylation

#### (i) Physiological implications in normal cells

The discussion in the previous section raises the possibility that N232 glycosylation modulates the enzymatic activity as well as the solubility of ENTPD5, and that such modulation could influence cellular glycoprotein folding capacity ^2,3,5^. A practical problem is that there is currently little evidence concerning the relationship between glycosylation site occupancy at N232 and cellular status, such as specific gene expression, protein quality control, and cell growth. However, N232 was experimentally identified as the major glycosylation site and its N-X-S/T sequon was broadly conserved among ENTPD5 orthologs. These results suggest that N232 glycosylation may act as a conserved modulatory feature of ENTPD5 (Fig. 2B).

The potential significance of glycosylation-dependent activity can be considered as follows: N-glycosylation site occupancy of an N-X-S/T sequon is influenced by the availability of mature lipid-linked oligosaccharide (LLO) donors, the local protein environment, and the timing of folding relative to oligosaccharyl transferase-mediated transfer ^40–42^. In addition, Araujo et al. ^43^ showed that cellular metabolic flux can regulate N-glycosylation by limiting UDP-GlcNAc production through the hexosamine pathway. If N232 occupancy varies with ER glycosylation capacity, high LLO availability could favor the formation of the lower-activity glycosylated form, whereas limited LLO availability could increase the fraction of the higher-activity deglycosylated form. Such a mechanism could help maintain UDP-glucose utilization under conditions where glycosylation capacity is limited. Such glycosylation-dependent tuning could represent a feedback-like mechanism. This model remains to be tested by measuring endogenous ENTPD5 N232 occupancy under defined metabolic or ER-stress conditions.

In addition, the systematic deviations from the Michaelis–Menten model observed for the deglycosylated and high-mannose forms raise the possibility that ENTPD5 activity is lowered by the accumulation of reaction products (Fig. 4F, G), which could also provide a feedback-like mechanism that limits UDP hydrolysis as product levels increase. Since UMP participates in the exchange that supplies UDP-glucose to the ER lumen, a potential effect of UMP on ENTPD5 activity could link UDP hydrolysis to nucleotide-sugar transport and glycoprotein quality control. However, the observed deviations do not establish product inhibition or identify the responsible product. Further experiments are needed to test the effects of UMP and inorganic phosphate on ENTPD5 activity and to determine whether such regulation could occur at physiologically relevant concentrations.

Our CD measurements (Fig. 3) also indicated that the N232 glycan enhances the persistence of soluble protein after thermal unfolding. This effect and the above glycosylation-dependent changes in activity may seem counterintuitive if the glycan is viewed solely as a stabilizing or deactivating modification. However, they can be reconciled by considering N232 glycosylation as a mechanism that tunes the functional state of ENTPD5 in the ER lumen. Glycosylated ENTPD5 may represent a soluble but moderately active form, whereas non-glycosylated ENTPD5 may be catalytically more active but more susceptible to irreversible aggregation. In this way, N232 glycosylation could couple enzymatic activity with proteostatic control, potentially preventing excessive ENTPD5 activity while maintaining a soluble functional pool in the ER. Such regulation may contribute to feedback control of the ER glycoprotein-folding cycle, in which ENTPD5-dependent UDP hydrolysis is linked to nucleotide-sugar transport and glycoprotein maturation.

The sequence alignment analysis revealed another aspect. The elephant and naked mole-rat are mammals known for unusual cancer resistance, but they did not share a cancer-resistance-specific alteration in the predicted ENTPD5 N-glycosylation sequons. Rather, the retention of the N232-equivalent sequon in these species, together with its broad conservation across vertebrates, supports the idea that this site is maintained primarily by intrinsic structural or functional constraints on ENTPD5.

#### (ii) Potential implications of ENTPD5 allosteric regulation for cancer therapy

ENTPD5 has been implicated in cancer progression through its role in maintaining ER glycoprotein-folding capacity. In cancer cells, elevated protein synthesis and increased secretory and membrane protein production impose a high burden on the ER folding machinery. Consistent with this view, Fang et al. ^2^ reported that ENTPD5 expression is upregulated in tumor cells and supports protein N-glycosylation, the Warburg effect, and cell proliferation. In addition, de Campos et al. ^44^ reported cancer-associated ENTPD5 splicing variants, suggesting that alterations in ENTPD5 structure or activity may be linked to cancer-related phenotypes. These observations indicate that quantitative or qualitative changes in ENTPD5 function may contribute to the adaptation of cancer cells to increased ER stress and glycoprotein folding demand.

In the present study, we do not propose a direct link between altered ENTPD5 glycosylation status and cancer development, because direct experimental evidence for cancer-dependent changes in ENTPD5 glycosylation is currently lacking. Instead, our results provide insight into how ENTPD5 activity may be modulated by a structural element distant from the catalytic site. Specifically, the finding that N232 glycosylation alters ENTPD5 activity suggests that ENTPD5 may possess an allosteric regulatory mechanism, in which a non-catalytic modification can influence enzymatic function. This concept may be relevant for therapeutic strategies targeting ENTPD5 in cancer. Complete inhibition of ENTPD5 could impair ER glycoprotein quality control not only in cancer cells but also in normal cells, potentially causing undesirable cellular stress. In contrast, allosteric modulation may allow abnormal ENTPD5 activity in cancer cells to be attenuated or normalized without fully blocking the basal activity required for normal ER function. Furthermore, an allosteric strategy may also provide greater selectivity than orthosteric inhibition^45,46^, because an allosteric site or regulatory mechanism specific to ENTPD5 would be less likely to affect other UDPases with conserved catalytic sites.

In conclusion, the present findings suggest that ENTPD5 activity may be controlled allosterically by structural modulation outside the catalytic site. However, they do not reveal whether or how ENTPD5 glycosylation itself is altered during oncogenesis. Because cancer cells appear to depend on enhanced ENTPD5 function to sustain ER glycoprotein folding capacity, reducing aberrantly elevated ENTPD5 activity toward normal levels, rather than completely inhibiting the enzyme, may represent a therapeutic concept. Further elucidation of the potential allosteric mechanism proposed in this study could therefore open a new avenue for the development of ENTPD5-targeted allosteric modulators.

## Accession Codes

The UniProtKB accession numbers for the ENTPD5 sequences analyzed in this study are as follows: Human (Homo sapiens), O75356; Chimpanzee (Pan troglodytes), A0A2I3RJZ8; Rhesus macaque (Macaca mulatta), F7ANW3; Cow (Bos taurus), E1BPW0; Pig (Sus scrofa), A0A287BL48; African savanna elephant (Loxodonta africana), G3T6H2; Naked mole-rat (Heterocephalus glaber), G5C1N3; Rat (Rattus norvegicus), Q6P6S9; Mouse (Mus musculus), Q9WUZ9; Rabbit (Oryctolagus cuniculus), G1SRR4; Chicken (Gallus gallus), E1C1L6; Painted turtle (Chrysemys picta bellii), A0A8C3IRX1; Western clawed frog (Xenopus tropicalis), A0A8J1ILJ7; Zebrafish (Danio rerio), A0AB32T969.

## Supporting Information

Amino acid sequence of ENTPD5; SDS-PAGE analysis of glycosylation-site mutants; comparison of enzymatic deglycosylation treatments and reaction conditions; and multiple sequence alignment of vertebrate ENTPD5 orthologs (PDF).

## Acknowledgment

We thank Prof. Yasushige Yonezawa (Inst. Adv. Tech., Kindai University) for valuable discussions about data interpretation and putative enzymatic mechanism. This work was supported by JSPS KAKENHI [Grant Number 22K06106 (K.S.)]. The authors used Notion AI to assist with drafting portions of the manuscript and with English-language editing. The authors reviewed and edited the output and take responsibility for the final content.

