## Supplementary Information for "Glycosylation-dependent regulation of ectonucleoside triphosphate diphosphohydrolase 5 activity"

*Corresponding author: Kazumasa Sakurai, E-mail: sakurai@waka.kindai.ac.jp;

phone: +81-736-77-0345 (ex. 5004)

<u>MATSWGTVFF MLVVSCVCSA VSHRNQQTWF EGIFLSSMCP INV</u>SASTLYG 50<br>
IMFDAGSTGT RIHVYTFVQK MPGQLPILEG EVFDSVKPGL SAFVDQPKQG 100<br>
AETVQGLLEV AKDSIPRSHW KKTPVVLKAT AGLRLLPEHK AKALLFEVKE 150<br>
IFRKSPFLVP KGSVSIMDGS DEGILAWVTV NFLTGQLHGH RQETVGTLDL 200<br>
GGASTQITFL PQFEKTLEQT PRGYLTSFEM F**NST**YKLYTH SYLGFGLKAA 250<br>
RLATLGALET EGTDGHTFRS ACLPRWLEAE WIFGGVKYQY GGNQEGEVGF 300<br>
EPCYAEVLRV VRGKLHQPEE VQRGSFYAFS YYYDRAVDTD MIDYEKGGIL 350<br>
KVEDFERKAR EVCDNLE**NFT** SGSPFLCMDL SYITALLKDG FGFADSTVLQ 400<br>
LTKKVNNIET GWALGATFHL LQSLGISH 428

Figure SI1. The amino acid sequence of ENTPD5. The region in red is predicted to be a signal sequence. The underlined region corresponds to the region omitted from the construct used in this study. The sequences in bold indicate the putative N-glycosylation sequons.

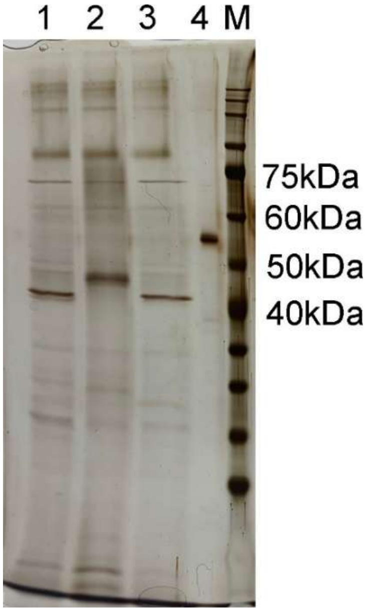


Figure SI2. Size analysis of $Q^{232}ST$, $Q^{368}FT$, and the double mutant by SDS-PAGE after small-scale expression. The samples are $Q^{232}ST$ (lane 1), $Q^{368}FT$ (lane 2), and the double mutant (lane 3). The sample in lane 4 is BSA, used as a size reference. Under the small-scale expression conditions, the addition of hyper-mannose glycans was not prominent, whereas the high-mannose form of ENTPD5 was predominant. $Q^{368}FT$ appeared to retain the high-mannose form. In contrast, the apparent molecular weight of $Q^{232}ST$ was lower than that of $Q^{368}FT$ but similar to that of the double mutant, suggesting that Asn232 is the major glycosylation site under these expression conditions.

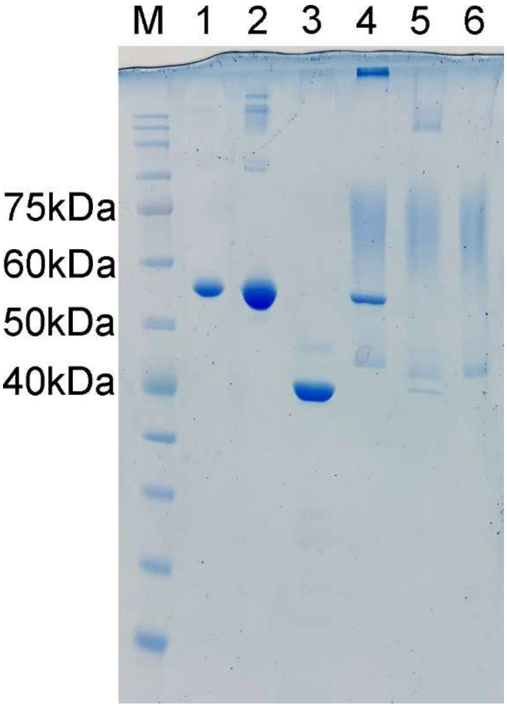


Fig. SI3. Preliminary comparison of the deglycosylation efficiencies of Endo H, mannosidase α1-6, and mannosidase α1-2,3,6. The conditions for the deglycosylation reactions are listed in Table SI1. All reactions were performed under non-denaturing conditions. The reaction mixtures were subjected to SDS-PAGE after a 1 h incubation. The samples are 0.1 and 0.3 mg/mL BSA (lanes 1 and 2, respectively), expressed ENTPD5 samples reacted with Endo H (lane 3), mannosidase α1-6 (lane 4), mannosidase α1-2,3,6 (lane 5), and expressed ENTPD5 alone (lane 6). The resulting band at around 43 kDa is considered to represent ENTPD5 following glycan removal. Because the band around 43 kDa was most prominent in the Endo H-treated sample, Endo H was selected for glycan removal from expressed ENTPD5.

Table SI1. Reaction conditions for the preliminary deglycosylation experiments.

| Endo H | mannosidase α1-6 | mannosidase α1-2,3,6 | Negative control |
| --- | --- | --- | --- |
| 1.9 g/L ENTPD5 3 μL | 1.9 g/L ENTPD5 3 μL | 1.9 g/L ENTPD5 3 μL | 1.9 g/L ENTPD5 3 μL |
| 10×Glyco Buf3 2 μL | 10×Glyco Buf1 2 μL | 10×Glyco Buf4 2 μL | 10×Glyco Buf3 2 μL |
| Enz. Solution 0.2 μL | Enz. Solution 0.5 μL | Enz. Solution 0.5 μL | |
| 0.5 mM $CaCl_2$ 1 μL | 10×BSA 0.2 μL | 10×Zinc Sol. 2 μL | |
| Water 13.8 μL | Water 14.3 μL | Water 12.5 μL | Water 15 μL |
| Total 20 μL | Total 20 μL | Total 20 μL | Total 20 μL |

```
HUMAN      -----------------------------------------MATSWGT--VFFMLVVSCV
CHIMPANZEE -----------------------------------------MATSWGT--VFFMLVVSCV
MACAQUE    -----------------------------------------MATSRGA--VFFMLAVSCV
BOVINE     -----------------------------------------MALYQGA--AFFMLVASCV
PIG        -----------------------------------------M------------------
ELEPHANT   --SHKPLHICDRCC-------------YSNKSVDPPHLQERMATSWGA--AFFMLVASCV
NAKED      -----------------------------------------MATTRSA--AIFTLVISCV
RAT        -----------------------------------------MATSWAS--V-FLLIIAYV
MOUSE      -----------------------------------------MATSWGA--V-FMLIIACV
RABBIT     -----------------------------------------MTACWGA--VFLMLVASCV
CHICKEN    -----------------------------------------MTSSRLP--VLLALVFSSL
TURTLE     -----------------------------------------MAATWLA--IFLMLTLSSI
XENOPUS    M----PAEVTSEYV-LGQKKVIALHQAYIQSYIRTRTITFSMKMEWKVSFVFMILAACMI
ZEBRAFISH  MNLLYPAPLSAALADLGQ-------------------MVMKMMMFWLLP-VWTLLLLSSS

HUMAN      CSAVSHRNQ------QTWFEGIFLSSMCPINVSASTLYGIMFDAGSTGTRIHVYTFVQKM
CHIMPANZEE CSTVSHRNQ------QTWFEGIFLSSMCPINVSASTLYGIMFDAGSTGTRIHIYTFVQKM
MACAQUE    CSAVSHRDQ------QTWFEGIFLSSMCPINVSTSTLYGIMFDAGSTGTRIHVYTFVQKM
BOVINE     CSTVFHREQ------QTWFEGVFLSSMCPVNVSAGTLYGIMFDAGSTGTRIHVYTFVQKV
PIG        ------------------------------------------------------------
ELEPHANT   CSTVFHRDQ------QTWFEGVFLSSMCPVNVSASTLYGIMFDAGSTGTRIHVYTFVQKI
NAKED      CSTVFHRDQ------QTWFEGVFLSSMCPINISASTFYGIMFDAGSTGTRIHVYTFVQKI
RAT        GGTVFYREQ------QTWFEGVFLSSMCPVNVSAGTFYGIMFDAGSTGTRIHVYTFVQRT
MOUSE      GSTVFYREQ------QTWFEGVFLSSMCPINVSAGTFYGIMFDAGSTGTRIHVYTFVQKT
RABBIT     CGTVFHRDQ------QTWFEGVFLSSMCPVNVSANTFYGIMFDAGSTGTRIHVYTFVQKN
CHICKEN    SPVLSHSNR------EMWFQDLFPPNTCPINAKTKTFYGIMFDAGSTGTRIHIYTFVQKS
TURTLE     YCIVSHPSP------EMWFQGLFPSSVCLANARTNTFYGIMFDAGSTGTRIHIYTFVQKN
XENOPUS    DFSLCHMEP------TNTLKSVLPLATSGQNSHSDTIYGIMFDAGSTGTRIHIYRFKQRA
ZEBRAFISH  ASSSSPPSSSAAADFSVRFGHTLPSLSRPANS-TQIFYGIMFDAGSTGTRIHVYTFIQRE

HUMAN      P---GQLPILEGEVFDSVKPGLSAFVDQPKQGAETVQGLLEVAKDSIPRSHWKKTPVVLK
CHIMPANZEE P---GQLPILEGEVFDSVKPGLSAFVDQPKQGAETVQGLLEVAKDSIPRSHWKKTPVVLK
MACAQUE    P---GQLPILEGEVFDSVKPGLSAFVDQPKQGAETVQGLLEVAKDSIPRSHWKKTPVVLK
BOVINE     PDNTGQLPVLEGEIFDSVKPGLSAFVDQPKQGAETVQELLEVAKDSIPPSHWKRTPVVLK
PIG        -DKIGELPILEGEIFESVKPGLSAFVDQPKQGAETVQELLEVAKDSIPRSHWKRTPVVLK
ELEPHANT   P---GQPPILEGEIFDSVKPGLSAFVDQPKQGAETVQGLLEVAKDSVPRSHWKRTPVVLK
NAKED      Q---GQLPVLEGEIFESLKPGLSAFADQPKQGAETVRVLLEVAKDSIPRSHWKRTPVVLK
RAT        S---GQLPFLEGEIFDSVKPGLSAFVDQPKQGAETVQELLEVAKDSIPRSHWKRTPVVLK
MOUSE      A---GQLPFLEGEIFDSVKPGLSAFVDQPKQGAETVQELLEVAKDSIPRSHWERTPVVLK
RABBIT     P---GQLPILEGEIFESVKPGLSAFVDHPKKGAETVQGLLDMAKDSIPRSHWKMTPVVLK
CHICKEN    P---EILPELEGEIFESVKPGLSAYADQPEKGAESVKRLLDMAIDAVPPHLWKKTPVVLK
TURTLE     P---EQPPELDGEIFESVKPGLSAYVDQPEKGAETVKGLLKMAKEAVPRSHWKETPVVLK
XENOPUS    R---GSHLELEGEVFESIKPGLSAFADQPKKGAATVRLLLDLAQKEVPSTQWSHTPVVLK
ZEBRAFISH  P---DGLPVLDNEMFHSMKPGLSAYADMPEIAGHTVRQLLRVAKKTVPPLEWKRTPLVFR

HUMAN      ATAGLRLLPEHKAKALLFEVKEIFRKSPFLVPKGSVSIMDGSDEGILAWVTVNFLTGQLH
CHIMPANZEE ATAGLRLLPEHKAKALLFEVKEIFRKSPFLVPKGSVSIMDGSDEGILAWVTVNFLTGQLH
MACAQUE    ATAGLRLLPEHKAKALLFEVKEIFRKSPFLVPKDSVSIMDGSDEGILAWVTVNFLTGQLH
BOVINE     ATAGLRLLPEEKAEALLFEVKEIFKKSPFLVPDDSVSIMDGSYEGILAWVTVNFLTGQLH
PIG        ATAGLRLLPEEKAEALLFEVREIFKKSPFLVPDDSVSIMDGSYEGVLAWVTVNFLTGQLH
ELEPHANT   ATAGLRLLPEHKAQALLSEVREILKKSPFLVPDDSVSIMDGSYEGILAWVTVNFLTGQLH
NAKED      ATAGLRLLPEQKAQALLFEVEEAFKKSPFLVPDDSVSIMDGSSEGILAWITVNFLTGQLH
RAT        ATAGLRLLPEQKAQTLLLEVEEIFKNSPFLVPDDSVSIMDGSYEGILAWVTVNFLTGQLH
MOUSE      ATAGLRLLPEQKAQALLLEVEEIFKNSPFLVPDGSVSIMDGSYEGILAWVTVNFLTGQLH
RABBIT     ATAGLRLLPGQKAQALLLEVEEIFKKSPFLVPDDSVGIMDGSDEGILAWVTVNFLTGQLH
CHICKEN    ATAGLRLLSEEKAQALLSEVKEVFEESPFLVPEDSVSIMDGSYEGILAWITVNFLTGQLS
TURTLE     ATAGLRLLPEPKAQALLSEVREVFEESPFLVPNNSVSIMDGSSEGVLAWITVNFLTGQLY
XENOPUS    ATAGLRLLPETQSDALLSEVREVFRESPFLVPENSVSIINGADEGIFAWITVNFLTGRLH
ZEBRAFISH  ATAGLRLLPAAKAHALLEEVQDVFDESPFYVPPDSVRIMNGTSEGILAWVTVNFLTGRLE

HUMAN      GHRQETVGTLDLGGASTQITFLPQFEKTLEQTPRGYLTSFEMFNSTYKLYTHSYLGFGLK
CHIMPANZEE GHRQETVGTLDLGGASTQITFLPQFEKTLEQTPRGYLTSFEMFNSTYKLYTHSYLGFGLK
MACAQUE    DHRQETVGTLDLGGASTQITFLPQFEKTLEQTPRGYLTSFEMFNSTYKLYTHSYLGFGLK
BOVINE     GHNQETVGTLDLGGASTQITFLPQFEKTLEQTPRDYLTSFEMFNSTYKLYTHSYLGFGLK
PIG        GHSQETMGTLDLGGASTQITFLPQLEKTLEQTPRGYLTSFEMFNSTYKLYTHSYLGFGLK
ELEPHANT   GHSQKTVGTLDLGGASTQITFLPLFEKTLEQTPQGYLTSFEMFNRTYKLYTHSYLGFGLK
NAKED      SHSQETVGTLDLGGASTQITFLPQFEKTLEQTPRGYLTSFEMFNSTYKLYTHSYLGLGLK
RAT        GRGQETVGTLDLGGASTQITFLPQLEKTLEQTPKGYLASFEMFNSTFKLYTHSYLGFGLK
MOUSE      GRGQETVGTLDLGGASTQITFLPQFEKTLEQTPRGYLTSFEMFNSTFKLYTHSYLGFGLK
RABBIT     GRGQETVGTLDLGGASTQITFLPKFKKTLEQTPKDYLTSFEMFNSTYKLYTHSYLGFGLK
CHICKEN    GQNQHTVGTLDLGGASTQITFLPRFEETLKESPTDFLTSFEMFNSTYKLYTHSYLGFGLK
TURTLE     GQNQQTVGTLDLGGASTQITFLPRSEETLEQTPVDFVTSFEMFNSTYKLYTHSYLGFGLK
XENOPUS    --SHRTVGILDLGGGSTQITFLPLTKNTLDQTPHDFLASVELFNSTYRLYTHSYLGLGLK
ZEBRAFISH  RNTEKTVGILDLGGGSTQITFLPKSKKTIEAAPPDYISRFQMFNCSYQLYTHSYLGNGIK
```

```
HUMAN      AARLATLGALETEGTDGHTFRSACLPRWLEAEWIFGGVKYQYGGNQE-GEVGFEPCYAEV
CHIMPANZEE AARLATLGALETEGTDGHTFRSACLPRWLEAEWIFGGVKYQYGGNQE-GEVGFEPCYAEV
MACAQUE    AARLATLGALETEGTDGHTFRSACLPRWLEAEWIFGGVKYQYGGNQE-GEVGFDPCYAEV
BOVINE     AARLATLGALETAGIDGYTFRSACLPRWLEAEWIFGGVKYQYGGNQEAGEVGFEPCYAEV
PIG        AARLATLGALETEGIDGHTFRSACLPRWLEAEWIFGGVKYQYGGNQE-GEVGFEPCYAEV
ELEPHANT   AARLATLGALETEGIDGQTFRSACLPRWLEAEWIFGGVKYQYGGNQE-GEMGFEPCYAEV
NAKED      AARLATLGALETEAVEGHTFRSACLPRWLEAEWIFGGVKYQYGGNQE-GKVGFEPCYAEV
RAT        AARLATLGALEAEGTDGHTFRSACLPRWLEAEWIFGGVKYQYGGNQE-GEMGFEPCYAEV
MOUSE      AARLATLGALEAKGTDGHTFRSACLPRWLEAEWIFGGVKYQYGGNQE-GEMGFEPCYAEV
RABBIT     AARLATLGALETEGIDGHTFRSACLPRWLEAEWIFGGVKYQYGGNQE-GDMGFEPCYAEV
CHICKEN    AARLATLGALNTEVADRQMFRSSCLPKQLEAEWHFGGVKYRYGGNKE-GETGFKPCYLEV
TURTLE     AARLATLGALEMKAVDGQMFRSSCLPKRLEAEWHFGGVRYQYGGNRE-GETGFEPCYSEV
XENOPUS    LARLAVLGVSEDNDQQKQFFHSNCFLHGVKGEWSFAGVTLKYEKKSD-GQSGFDACYSEI
ZEBRAFISH  AARLSALGALNADGLEKKLFRSSCLSRSHTAEFSFGGVSYHVSGDIS-GVRGYKACYQEL

HUMAN      LRVVRGKLHQPEEVQ-RGSFYAFSYYYDRAVDTDMIDYEKGGILKVEDFERKAREVCDNL
CHIMPANZEE LRVVRGKLHQPEEVQ-RGSFYAFSYYYDRAVDTDMIDYEKGGILKVEDFERKAREVCDNL
MACAQUE    LRVVQGKLHQPEEVQ-RGSFYAFSYYYDRAVDTDMIDYEKGGILKVEDFERKAREVCDNL
BOVINE     LRVVQGKLHQPDEVQ-RGSFYAFSYYYDRAVDTDMIDYEKGGVLKVEDFERKAREVCDNL
PIG        LRVVQGKLHQPDEVQ-RSSFYAFSYYYDRAVDTDMIDYEKGGVLKVDDFERKAKEVCDNL
ELEPHANT   QRVVQGKLHQPDEVQ-RSSFYAFSYYYDRAVDTDMIDYEKGGVLKVEDFEKKAREVCDNL
NAKED      LRVVQGKLHQPEEIR-GSSFYAFSYYYDRAVETDMIDYEKGGLLKVEDFERKAREVCDNL
RAT        RRVVQGKLHQPEEIR-GSSFYAFSYYYDRAAETHLIDYEKGGVLKVEDFERKAREVCDNL
MOUSE      LRVVQGKLHQPEEVR-GSAFYAFSYYYDRAADTHLIDYEKGGVLKVEDFERKAREVCDNL
RABBIT     LRVVQGKLHQPEEVQ-RSSFYAFSYYYDRAVDTGMIDYAKGGVLKVEDFERKAREVCDNL
CHICKEN    LKVVKGKLHQPDEIR-GSSFYAFSYYYDRAADTNLIDYEQGGVLEVRDFERKAKEVCDNM
TURTLE     VKVVQGKLHQPDEIR-RRSFYAFSYYYDRAVDTDLIDYEKGGVLEVRDFERKAKEVCDNM
XENOPUS    LPIIQDKLHQVPEMQ-HSPFYAFSYYYDRAADANLIDHMHGGVLQVYDFAKSAKEVCERT
ZEBRAFISH  VKVVKGIIKQPLELRDSSSFYAFSYYYDHAVEAGLIDEQRGGAVKVRDFRKTARQVCNRP

HUMAN      ENFTSGSPFLCMDLSYITALLKDGFGFADSTVLQLTKKVNNIETGWALGATFHLLQSLGI
CHIMPANZEE ENFTSGSPFLCMDLSYITALLKDGFGFADSTVLQLTKKVNNIETGWALGATFHLLQSLGI
MACAQUE    ENFTSGSPFLCMDLSYITALLKDGFGFADSTVLQ------------------YLNPYLSP
BOVINE     ENFTSGSPFLCMDLSYITALLKDGFGFASSTVLQLTKKVNNIETGWALGATFHLLQSLGI
PIG        ENFTSGSPFLCMDLSYITALLKDGFGFAGSTILQLTKKVNNIETGWALGATFHLLQSLGI
ELEPHANT   ENFTSGSPFLCMDLSYITALLKEGFGFADSTILQLTKKVNNIETGWALGATFHLLQSLDI
NAKED      ENFTSSSPFLCMDLSYITALLKDGFGFADSTILQLTKKVNNIETGWALGATFHLLQSLGI
RAT        ESFSSGSPFLCMDLSYITALLKDGFGFEDGTLLQLTKKVNNIETGWALGATFHLLQSLGI
MOUSE      GSFSSGSPFLCMDLTYITALLKDGFGFADGTLLQLTKKVNNIETGWALGATFHLLQSLGI
RABBIT     EKFSSGSPFLCMDLSYITALLKDGFGFADSTVLQCTGR--------------------GT
CHICKEN    ERFSSASPFLCMDLTYITALLKEGFGFRDNTLLQLTKKVNNIETSWTLGATFHLLQSLGI
TURTLE     DRYTSASPFLCMDLSYITALLKEGFGFGDNTLLQLTKKVNNIETSWALGATFHLLQSLGL
XENOPUS    EQSPTHSHFLCMDLTFITALLKEGFGFEDNTSLQLTKKMYDVEMSWTLGAIFHVLQSLHQ
ZEBRAFISH  ARHTQLNQFLCMDLTYITCLLKDGFGFKESTVLQLTKKVRNVETSWALGAAIDHFQKSRI

HUMAN      SH
CHIMPANZEE SH
MACAQUE    SH
BOVINE     SH
PIG        SH
ELEPHANT   SH
NAKED      SH
RAT        TS
MOUSE      TS
RABBIT     SQ
CHICKEN    TY
TURTLE     SH
XENOPUS    QK
ZEBRAFISH  -H
```

Figure SI4. Multiple sequence alignment of representative vertebrate ENTPD5 orthologs.
Representative ENTPD5 amino acid sequences annotated in UniProt[1] were aligned using MAFFT version 7.511 [2,3]. The full-length alignment is shown. N-glycosylation sequons are highlighted. Green indicates sequons identical to the corresponding human sequence, and cyan indicates N-X-S/T sequons that differ from the corresponding human sequence. Red indicates sequences that do not conform to the N-X-S/T consensus motif.
